# Diffusion MRI Signatures in Subdivisions of the Cingulum Across the AD Risk Continuum

**DOI:** 10.64898/2026.12.17.775030

**Authors:** Santiago Mezzano, Reece P Roberts, Flavio Dell’Acqua, Amelia Le Comte, Lenore Tahara-Eckl, Cameron Heyman, Christina Ilse, Susan Yates, Keith Woods, Arwen Markwick, Vanessa Gray, Annabel Dawson, Ian J Kirk, Tracy R Melzer, Campbell J Le Heron, Kiri L Brickell, John C Dalrymple-Alford, Tim J Anderson, Nicholas J Cutfield, Lynette J Tippett, Catherine A Morgan, the NZ-DPRC

## Abstract

The cingulum is a major white matter bundle linking frontal, parietal and medial temporal cortices, supporting memory, executive function and spatial navigation. It is consistently reported as a white matter structure affected early in neurodegenerative diseases, including Alzheimer’s disease. Yet the cingulum is not uniform: fibres join and leave along its length, suggesting varied connections and functions. Examining its subgenual, retrosplenial and parahippocampal subdivisions separately and reconstructed from each participant’s own tractogram, may therefore offer sensitivity to early disease-related change and specificity to individual cognitive functions. We analysed diffusion MRI data from 348 participants in four clinically derived subgroups attending the New Zealand Dementia Prevention Research Clinics: cognitively unimpaired controls (n = 63), subjective cognitive decline (n = 87), amnestic mild cognitive impairment (n = 157) and Alzheimer’s disease dementia (n = 41). Subdivisions were segmented from a cohort-level tractogram with streamlines projected back to each participant’s native space.

---

Mean diffusivity, mean kurtosis and hindrance-modulated orientational anisotropy were extracted and compared across subdivisions and groups with linear mixed-effects models, and correlated with cognition, adjusting for age, sex and education. All three metrics differed between subdivisions (all P < 0.001). Between group differences in the parahippocampal cingulum were evident for all three microstructural metrics; the subgenual cingulum differed between groups for mean diffusivity only, and the retrosplenial cingulum did not differ between groups. Parahippocampal mean diffusivity was highest in Alzheimer’s disease dementia; however, mean kurtosis followed an inverted-U pattern that peaked in subjective cognitive decline. Parahippocampal diffusion metrics were most strongly associated with episodic memory. Raised kurtosis in subjective cognitive decline may reflect an early glial response preceding neurodegeneration, which warrants longitudinal and biomarker validation.

## Background

The cingulum is a major white matter association bundle located deep within the cingulate gyrus spanning the orbitofrontal cortex to the temporal pole along the dorsal surface of the corpus callosum (Bubb et al., 2018). It carries bidirectional fibres of variable length that span multiple cortical regions, including frontal, cingulate and retrosplenial cortices, as well as longer projections to subcortical and medial temporal structures, including the anterior thalamic nuclei, laterodorsal thalamic nucleus, amygdala, parahippocampal cortex and subicular cortices (Heilbronner & Haber, 2014; Jones et al., 2013. This complex anatomy means that the cingulum serves as a critical structural substrate for a range of higher-order cognitive functions (Bush et al., 2000; Kollenburg et al., 2025; Leech & Sharp, 2014; Vann et al., 2009).

The cingulum is not a unitary or structurally uniform tract. Axonal tracing studies in nonhuman primates established that fibres join and leave along the length of the cingulum, with only a small proportion traversing the full extent of the bundle (Baleydier & Mauguiere, 1980; Heilbronner & Haber, 2014; Mufson & Pandya, 1984; Vogt & Pandya, 1987). In humans, Jones et al. (2013) used in-vivo diffusion MRI (dMRI) tractography to define three key distinct subdivisions: the subgenual cingulum (SGC), retrosplenial cingulum (RSC), and parahippocampal cingulum (PHC). While not a direct measurement of the microstructure per se, variations in dMRI properties likely reflect underlying neurobiological differences in axon diameter, myelination, fibre packing density, and conduction velocity for each sub-division, which have evolved for the distinct functional demands of their respective cortical and subcortical targets (Heilbronner & Haber, 2014; Yamamoto et al., 2015).

Anteriorly, the SGC subdivision links subgenual and orbitofrontal cortices with the posterior cingulate and has been implicated in emotional regulation and executive function (Bush et al., 2000; Kollenburg et al., 2025; M. F. Rushworth et al., 2012).The RSC subdivision of the cingulum runs dorsal to the corpus callosum, linking anterior and mid-cingulate cortex with posterior cingulate and retrosplenial cortex. The retrosplenial cortex is implicated in spatial navigation and autobiographical memory (Maguire et al., 2003; Vann et al., 2009), with the RSC subdivision likely to support similar functions.

However, direct evidence linking RSC microstructure to spatial cognition in humans remains limited. Posteriorly, the PHC subdivision also supports episodic memory encoding and retrieval in its role as the primary hippocampal relay from the isthmus cingulate (Bush et al., 2000; Kollenburg et al., 2025; Maguire et al., 2003; Metzler-Baddeley et al., 2019; M. F. S. Rushworth et al., 2003; Vann et al., 2009).

All of these cognitive functions may be affected by neurodegenerative diseases (Ramanan et al., 2023), which supports evidence that the cingulum, as a whole, is consistently reported as vulnerable to Alzheimer’s disease (AD) neuropathology (Bubb et al., 2018; Chen et al., 2023; Lam et al., 2026; Sun et al., 2023). The current study examines whether its subdivisions undergo distinct patterns of microstructural change in across the clinical AD spectrum and how these relate to domain-specific cognitive decline (Li et al., 2022; Ricchi et al., 2025).

AD is primarily characterised by the accumulation of amyloid-β and tau pathology, associated with grey and white matter degeneration and neuroinflammation (DeTure & Dickson, 2019; Jack et al., 2018; Sheppard & Coleman, 2020; van Leijsen et al., 2018). These neurobiological changes may precede clinical symptoms by years to decades (Albert et al., 2011; Jack et al., 2016; Sperling et al., 2011). Individuals clinically at risk of developing AD-related dementia span a continuum - from cognitively unimpaired individuals, those with subjective cognitive decline (SCD), and those with mild cognitive impairment (MCI) which reflect progressively increasing risk for future dementia. SCD is classified by self-reported cognitive difficulties in the absence of objective impairment, yet can be associated at a group level with both elevated amyloid burden (Jessen et al., 2020) and white matter changes (Ohlhauser et al., 2019). MCI represents cognitive decline that is detectable on formal neuropsychological testing while functioning in everyday life remains largely preserved (Albert et al., 2011).

Interestingly, development of AD pathology does not affect the cingulum uniformly. Neurofibrillary tangles predominate first in the medial temporal lobe served by the PHC and appear in cingulate and frontal regions later (Braak & Braak, 1991). Subdivision-level analysis may therefore detect early localised changes that are missed by whole-tract analyses, providing more sensitive markers at the SCD and MCI stages, when intervention is likely to be most effective. Progression along the risk continuum for probable clinical AD dementia is accompanied by increasing brain atrophy, most commonly in the medial temporal lobe (Frisoni et al., 2010). This atrophy can make studying the cingulum at the subdivision level across the AD continuum methodologically challenging. The cingulum is a long, relatively thin curved bundle, in which its posterior segment runs directly alongside the hippocampus and the temporal horn of the lateral ventricle. As surrounding tissue atrophies and CSF spaces enlarge, the bundle becomes thinner and shifts position, so fewer voxels contain cingulum fibres and more voxels at its edges are partial-volumed with CSF, affecting tractography reconstructions as well as reliability of microstructural metrics estimation (Metzler-Baddeley, O’Sullivan, et al., 2012; Vos et al., 2011) To mitigate this issue, subdivisions are typically reconstructed for each individual participant (e.g., Jones et al., 2013), which is time-consuming and impractical in large cohorts. Automated alternatives for batch processing large data sets include using atlas-defined regions of interest (ROIs) warped into standard space or warping atlas ROIs to the participant’s native space (Ricchi et al., 2025). Ventricular enlargement and medial temporal volume loss reduce registration accuracy and an atlas-defined tract may no longer overlie the corresponding white matter in an individual brain, causing systemic biases across groups. To address these limitations the MegaTrack group-level approach (Dell’Acqua et al., 2025) was used in which each participant’s whole-brain tractography is warped to standard space and combined into a single cohort dataset. Subdivisions are then dissected and the individual participant streamlines are warped back to their native space for analysis. This improves the accuracy of tract-based measurements, since participant’s own reconstructed tracts are used, rather than from template-defined regions.

We first determined whether we could reliably reconstruct three cingulum subdivisions (SGC, RSC and PHC) across a large clinical sample (n = 348) spanning the clinically at-risk AD continuum, and whether the subdivisions had distinct microstructural profiles that support treating them as separate entities. Diffusion properties of interest comprise mean diffusivity (MD), the average magnitude of water diffusion across all directions (Basser & Pierpaoli, 1996); mean kurtosis (MK), the degree to which diffusion deviates from a Gaussian distribution, reflecting restricted diffusion (Jensen & Helpern, 2010); and hindrance-modulated orientational anisotropy (HMOA), a fibre-specific measure of white matter organisation that is less affected by crossing fibres than fractional anisotropy (FA) (Dell’Acqua et al., 2013). We hypothesized that each subdivision would differ systematically in their diffusion properties, consistent with previous reports (Jones et al., 2013; Ricchi et al., 2025).

Secondly, we determined whether the microstructure of the cingulum differs across the clinically at-risk AD continuum, and the nature of the differences between groups for the subdivisions. We hypothesized that group differences would be most pronounced in the PHC, as this portion of the cingulum lies adjacent to, and projects to and from, the entorhinal cortex and hippocampus, impacted in early AD pathology (Braak & Braak, 1991). These structures support episodic memory, typically a prominent domain affected by typical MCI and AD. Previous diffusion MRI studies have identified the posterior cingulum as one of the regions most affected in MCI and AD but have not provided comparisons across cingulum regions (Choo et al., 2010; Dalboni da Rocha et al., 2020; Y. Zhang et al., 2007).

Our third aim was to examine whether subdivision diffusion metrics are associated with domain-specific cognitive performance across the AD clinical risk continuum. Given the generally distinct cortical and subcortical targets of each subdivision, we hypothesised that SGC microstructure would be associated with executive function and PHC microstructure with episodic memory. Evidence linking the RSC to visuospatial processing is thus far limited but a test across the AD-risk spectrum may be informative.

## Methods

### Participants and Cognitive Assessment

Data from 348 participants enrolled in the New Zealand Dementia Prevention Research Clinics (DPRC), a multi-site longitudinal study of cognitive impairment and AD dementia (Tippett et al., 2023), were analyzed. Participants were clinically classified by an expert multidisciplinary team, informed by clinical, neuropsychological, and neuroimaging assessments (see Tippett et al., 2023 for further detail), as cognitively unimpaired (without subject concerns) controls (n = 63), SCD (n = 87), amnestic MCI (n = 157), or probable AD dementia (n = 41) (Table 1).

**Table 1.**
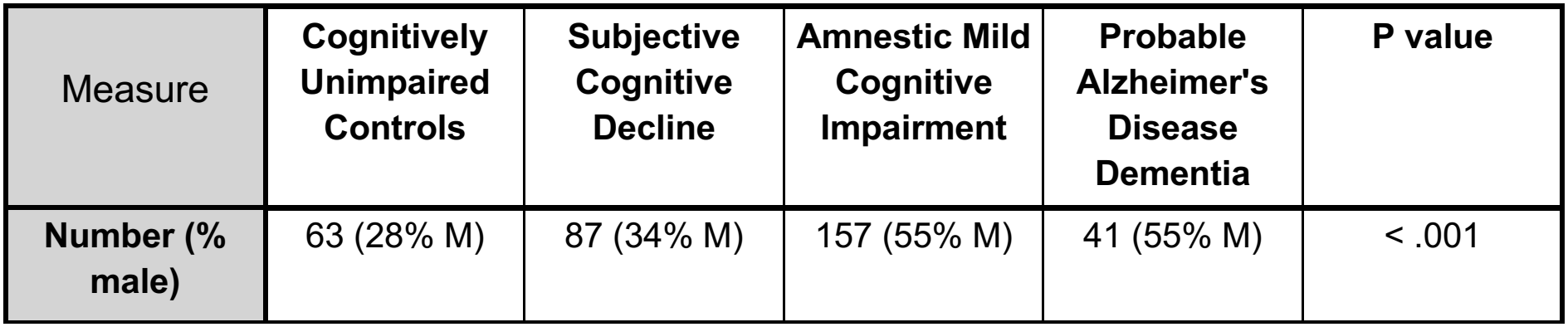
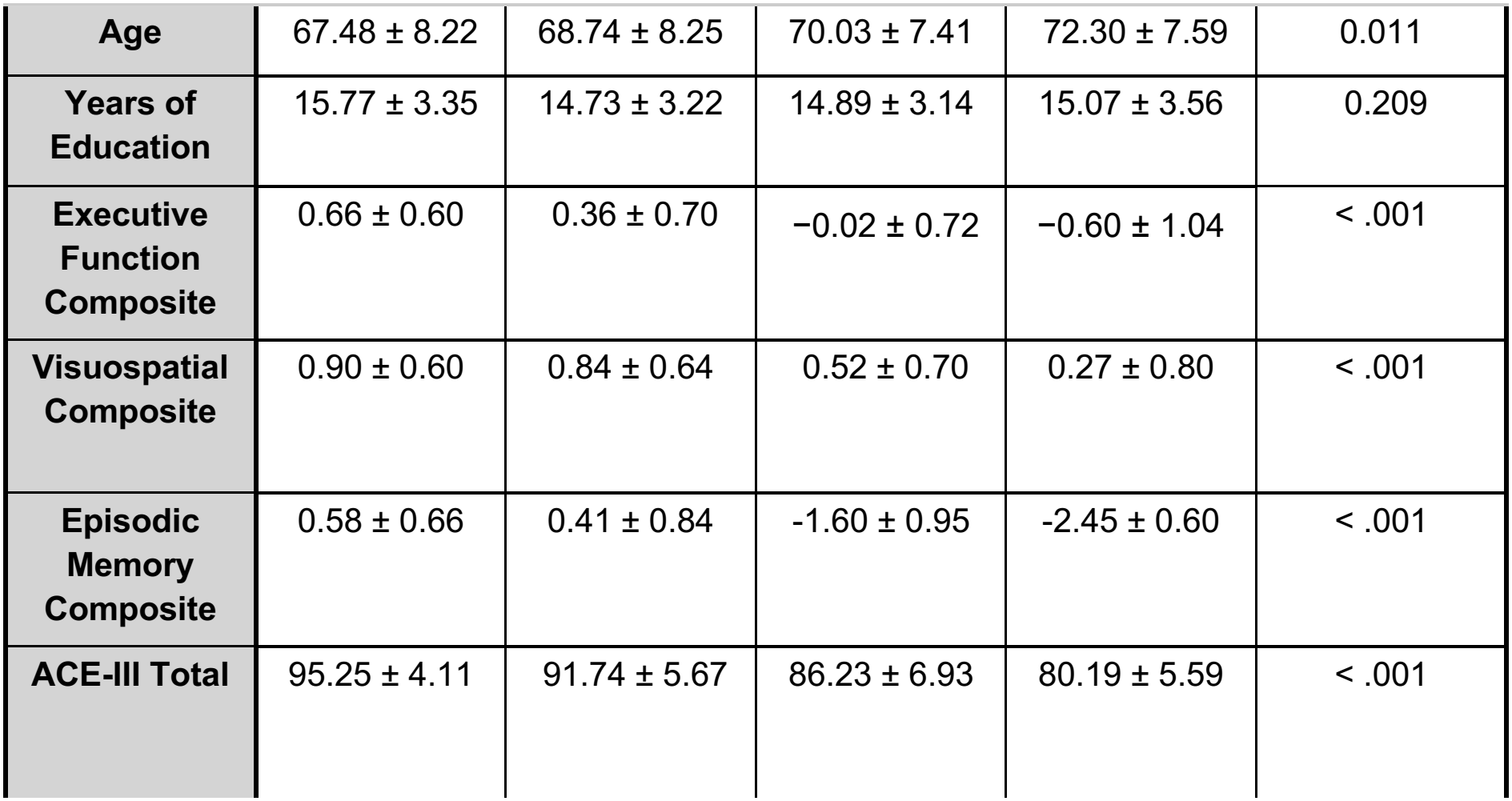
Demographics and Cognitive Scores. Abbreviations: ACE-III: Addenbrooke’s Cognitive Examination-III.

| Measure | **Cognitively Unimpaired Controls** | **Subjective Cognitive Decline** | **Amnestic Mild Cognitive Impairment** | **Probable Alzheimer's Disease Dementia** | **P value** |
|---|---|---|---|---|---|
| **Number (% male)** | 63 (28% M) | 87 (34% M) | 157 (55% M) | 41 (55% M) | < .001 |
| **Age** | 67.48 ± 8.22 | 68.74 ± 8.25 | 70.03 ± 7.41 | 72.30 ± 7.59 | 0.011 |
| **Years of Education** | 15.77 ± 3.35 | 14.73 ± 3.22 | 14.89 ± 3.14 | 15.07 ± 3.56 | 0.209 |
| **Executive Function Composite** | 0.66 ± 0.60 | 0.36 ± 0.70 | −0.02 ± 0.72 | −0.60 ± 1.04 | < .001 |
| **Visuospatial Composite** | 0.90 ± 0.60 | 0.84 ± 0.64 | 0.52 ± 0.70 | 0.27 ± 0.80 | < .001 |
| **Episodic Memory Composite** | 0.58 ± 0.66 | 0.41 ± 0.84 | -1.60 ± 0.95 | -2.45 ± 0.60 | < .001 |
| **ACE-III Total** | 95.25 ± 4.11 | 91.74 ± 5.67 | 86.23 ± 6.93 | 80.19 ± 5.59 | < .001 |

Cognition was assessed with the DPRC neuropsychological battery (Tippett et al., 2023). Global cognition was indexed by the Addenbrooke’s Cognitive Examination-III total score (ACE-III; (Hsieh et al., 2013); raw score, maximum 100). Three cognitive domain composites were derived from demographically corrected normative z-scores. The executive function composite was the mean z-score of four tests (DKEFs Category Switching, Letter Fluency, Interference/Colour Naming ratio, and Trails B/Trails A ratio). Visuospatial ability was the mean z-score of two tests without a memory component (Judgement of Line Orientation Test, WMS-IV Block Design). The memory composite was computed as the mean of verbal and visual delayed-recall z-scores across four tests (Rey Complex Figure Test, Brief Visuospatial Memory Test-Revised, California Verbal Learning Test-II, WAIS-IV Logical Memory-II). Of the 348 participants, cognitive data were unavailable for two, and a further participant lacked ACE-III, executive and visuospatial scores.

Group demographics and composite cognitive scores are detailed in Table 1.

### MRI acquisition

MRI scans were performed at each DPRC site in New Zealand (Auckland, Christchurch, and Dunedin) using 3 T Siemens scanners (Siemens Healthcare, Erlangen, Germany). Diffusion-weighted images were collected using a protocol informed by the UKBiobank and standardised across sites (Morgan et al., 2022), namely multi-band (MB) echo-planar imaging (EPI) spin-echo sequence (repetition time = 3600 ms; echo time = 92 ms, MB factor = 3; voxel size = 2 × 2 × 2 mm^3^; field of view = 208 × 208 × 144 mm^3^). Diffusion was encoded in 100 non-collinear directions (Jones et al., 1999), comprising 50 directions each at b = 1000 and 2000 s/mm^2^, and 6 interleaved volumes at b = 0 s/mm^2^. Three additional blip-reversed b = 0 s/mm^2^ images were collected for susceptibility-induced distortion correction.

### MRI Preprocessing

All diffusion images were preprocessed using an in-house pipeline derived from the DESIGNER protocol (Ades-Aron et al., 2018; Tahara-Eckl et al., 2026) and aligned with UK Biobank recommendations (Alfaro-Almagro et al., 2018), incorporating MP-PCA denoising, Gibbs ringing correction, susceptibility-induced distortion correction, eddy-current and motion correction, and bias-field correction.

### Tractography and cingulum subdivision dissection

Fibre orientation distributions (FODs) were estimated for each voxel using the damped Richardson–Lucy spherical deconvolution algorithm (Dell’Acqua et al., 2010). Whole-brain tractography was then performed on these FODs, using standard criteria: seeded from white matter voxels with FA > 0.15, propagated with a 1 mm step size, and terminated when FA fell below 0.15, the angular change exceeded 35°, or streamline length fell outside a 20–300 mm range. Cingulum subdivisions were then segmented with the MegaTrack framework which allows the elastic warping of individual participants whole-brain tractograms (see Figure 1A for examples) to MNI space and concatenates them into a single cohort tractogram. From this cohort tractogram, manual virtual dissection of the cingulum subdivisions could be performed once. The resulting tract definitions were then projected back to each participant’s native space, enabling anatomically accurate extraction of subject-specific tracts without the need for individual dissections.

**Figure 1.**
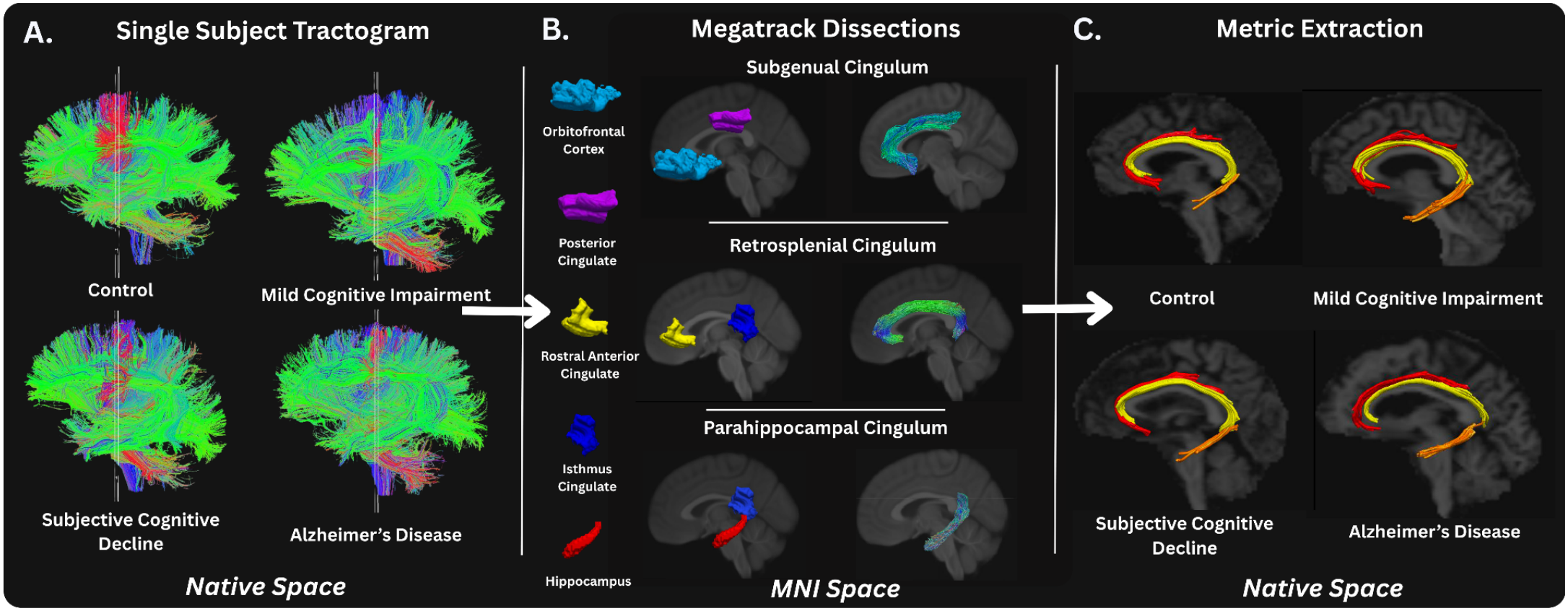
Overview of the cingulum bundle dissection and metric extraction pipeline. **(A)** Whole-brain tractograms in native space for each diagnostic group, generated using deterministic spherical deconvolution tractography were then registered, using non-linear transformation into MNI space and concatenated into a “Megatrack”. **(B)** MegaTrack MNI-space dissection of the three cingulum subdivisions: subgenual cingulum (SGC), retrosplenial cingulum (RSC), and parahippocampal cingulum (PHC). Coloured regions show the Freesurfer derived ROIs used to define inclusion and exclusion criteria for each subdivision. Tracts were dissected to separate cingulum subdivision tracts and remove spurious streamlines **(C)** Dissected tracts were inverse warped back to native space, where diffusion metrics ( MK, MD, HMOA) from the dissected bundles were extracted. Red: SGC; Yellow: RSC; Orange: PHC.

Three bilateral cingulum subdivisions were defined following the framework of Jones et al. (2013). Dissection was guided by inclusion (“EITHER END,” “AND”) and exclusion (“NOT”) regions of interest derived from FreeSurfer Desikan-Killiany-Tourville cortical parcellations in MNI space (Klein & Tourville, 2012) . The subgenual cingulum (SGC) was defined by EITHER END ROIs in the orbitofrontal cortex and posterior cingulate cortex (see Figure 1B). The retrosplenial cingulum (RSC) was defined by EITHER END ROIs in the rostral anterior cingulate and isthmus cingulate, with a NOT ROI on the orbitofrontal cortex to prevent overlap with the SGC. The parahippocampal cingulum (PHC) was defined by EITHER END ROIs in the hippocampus and isthmus cingulate, with an AND ROI on the parahippocampal area. Additional NOT ROIs were manually placed to remove spurious streamlines or streamlines from other tract bundles. These MegaTract dissections were performed by authors SM and ALC, and checked by experienced tractographer, co-author FD’A. Once the subdivisions were warped back to native space (see Figure 1C for examples), registration accuracy was verified by visual inspection of randomly selected participants (10 in each diagnostic group).

### 2.5 Diffusion metric estimation and extraction

MD and MK maps were derived from a diffusion kurtosis imaging (DKI) fit to the multi-shell data, performed with constrained weighted linear least squares in DESIGNER2. Following MegaTrack dissection, MK, MD and HMOA were extracted for each cingulum subdivision in each hemisphere, in each participant’s native space. MK and MDwere computed as streamline-weighted averages across the voxels traversed by each tract, with each voxel weighted by the number of streamlines passing through it. HMOA was sampled along each streamline from the FOD lobe aligned with the streamline direction and averaged across all points of the tract.

### Statistical analysis

Python libraries were used for statistical analysis (Python 3.13; statsmodels, SciPy). Prior to analysis, diffusion metrics were harmonized using ComBat (Fortin et al., 2017) implemented in Neurocombat. Scanner was entered as the batch variable and group, age and sex were included as biological covariates. Between group differences in age and years of education were assessed by one-way ANOVA and sex distribution by χ^2^ test.

### Examining differences in diffusion metrics between subdivisions

For each diffusion metric (MK, MD, HMOA), a linear mixed-effects model was fitted across the whole sample, with subdivision (SGC, RSC, PHC), hemisphere (left, right) and their interaction the within-subject fixed factors, and age, sex and years of education as covariates (three models). A participant-specific random intercept was included to account for the non-independence of measurements across subdivisions and hemispheres within participant. Fixed effects were tested with Type III F tests p-values for each effect were Benjamini–Hochberg corrected across the three models. Any significant main effect of subdivision was followed up with the three pairwise contrasts (SGC−RSC, SGC−PHC, RSC−PHC) of the estimated marginal means averaged over hemisphere, Tukey-corrected within each metric. To test if subdivision differences held in both hemispheres, contrasts were also computed separately for the left and right hemispheres, and each group (Table S1).

### Examining group differences within each subdivision

Group effects were then tested separately for each metric and subdivision (nine models). Each model included group (control, SCD, MCI, probable AD), hemisphere and their interaction as fixed factors, age, sex and years of education as covariates, and a random intercept per participant. Group main effects and group × hemisphere interactions were tested with Type III F tests and Benjamini–Hochberg corrected across the nine models. Where the corrected group effect was significant, six pairwise between group comparisons (C−SCD, C−MCI, C−AD, SCD−MCI, SCD−AD and MCI−AD) were performed on the estimated marginal means of the diffusion metric averaged over hemisphere and Tukey-adjusted. Post hoc effect sizes are reported as Cohen’s d.

### Examining subdivision microstructure and cognition

Associations between subdivision diffusion metrics and cognition were calculated across the whole cohort. Four cognitive outcomes were examined: global cognition (ACE-III total score) and the memory, executive function and visuospatial composites as described above.

Associations were quantified with partial Spearman correlations, controlling for age, sex and years of education. All 36 tests (3 metrics × 3 subdivisions × 4 outcomes) were corrected together using the Benjamini-Hochberg procedure, with significance set at p (FDR) < .05

## Results

The vast majority of subdivision tracts were successfully reconstructed for each participant with MegaTrack (Figure 1). From the 2,088 hemispheric tracts (348 participants × three subdivisions × two hemispheres), 2,058 (98.6%) were generated. The remaining 30 tracts (SGC, n = 12; RSC, n = 12; PHC, n = 6) from 28 participants, contained no streamlines after automated dissection and were therefore dissected manually, recovering 24 tracts from individuals native space ROIs and tractograms.

The 28 participants for which tracts were not successfully reconstructed by MegaTrack came from all four diagnostic groups (controls, n = 8; SCD, n = 8; MCI, n = 10; AD, n = 2), and all three sites (Auckland, n = 24; Christchurch, n = 1; Dunedin, n = 3), and the failure rate did not differ between groups (Fisher’s exact test, p = .380) or sites (p = .133). Even with attempting manual dissection, six tracts could not be reconstructed (SGC: two left, two right; PHC: two left), and the affected subdivision was excluded for those participants: the SGC for four participants (one per diagnostic group) and the PHC for two (both controls). Diffusion properties of the 24 manually re-dissected tracts did not differ systematically from those of automatically dissected tracts (covariate-adjusted z-scores, Wilcoxon p ≥ .25 for MK, MD and HMOA).

Final results were for 344 participants for the SGC (62 controls, 86 SCD, 156 MCI, 40 AD), 348 for the RSC (63 controls, 87 SCD, 157 MCI, 41 AD) and 346 for the PHC (61 controls, 87 SCD, 157 MCI, 41 AD), with all three subdivisions available for 342 participants.

### Aim 1: Diffusion properties of subdivisions of the cingulum

Mixed-effects model results for each diffusion metric are reported in Table 2. There was a significant main effect of subdivision for all three metrics (MK: F= 714.24; MD: F= 907.73; HMOA: F= 1531.87; all p values < .001). The subdivision × hemisphere interaction was significant for MK (F = 37.27, p < .001) and HMOA (F = 50.52, p < .001) but not MD (F = 2.06, p = .128), indicating that hemispheric asymmetry differed between subdivisions for these two metrics. Among the covariates, age was associated with all three metrics (MK: F = 25.49, p < .001; MD: F = 136.25, p < .001; HMOA: F = 5.47, p = .020), consistent with known age-related changes in white matter microstructure, and sex was associated with MK only (F = 22.44, p < .001). Years of education was not associated with any metric.

**Table 2.** Omnibus mixed-effects models of diffusion metrics across cingulum subdivisions. Linear mixed-effects models of cingulum diffusivity across subdivisions and hemispheres in the whole sample (n = 348). Models included subdivision, hemisphere and their interaction as within-subject fixed factors, age, sex and years of education as covariates, and a random intercept per participant.

| **Effect** | ***df*** | **F** | ***P (FDR)*** |
|---|---|---|---|
| **Mean kurtosis (MK)** |  |  |  |
| **Subdivision** | **2** | **714.24** | **< 0.001** |
| **Hemisphere** | **1** | **45.11** | **< 0.001** |
| **Subdivision x Hemisphere** | **2** | **37.27** | **< 0.001** |
| **Age** | **1** | **25.49** | **< 0.001** |
| **Sex** | **1** | **22.44** | **< 0.001** |
| Education | 1 | 0.90 | 0.344 |
| **Mean diffusivity (MD)** |  |  |  |
| **Subdivision** | **2** | **907.73** | **< 0.001** |
| Hemisphere | 1 | 3.68 | 0.055 |
| Subdivision x Hemisphere | 2 | 2.06 | 0.128 |
| **Age** | **1** | **136.25** | **< 0.001** |
| Sex | 1 | 0.64 | 0.425 |
| Education | 1 | 2.59 | 0.109 |
| **Hindrance-modulated orientational anisotropy (HMOA)** |  |  |  |
| **Subdivision** | **2** | **1531.87** | **< 0.001** |
| **Hemisphere** | **1** | **136.83** | **< 0.001** |
| **Subdivision x Hemisphere** | **2** | **50.52** | **< 0.001** |
| **Age** | **1** | **5.47** | **0.020** |
| Sex | 1 | 0.10 | 0.752 |
| Education | 1 | 0.15 | 0.695 |

Figure 2 shows the measured diffusion metrics of the three subdivisions for all individual participants. The profiles of each diffusion metric varied across the subdivisions but were consistent across participants within each metric. As can be seen in the plots (and confirmed with post hoc contrasts on estimated marginal means, see Table S1), MK followed a non-monotonic profile, highest in the RSC, lowest in the SGC and intermediate in the PHC (RSC > SGC < PHC). MD was similar in the RSC and SGC, and highest in the PHC (RSC ≈ SGC < PHC). A monotonic profile was found for HMOA, highest in the RSC and lowest in the PHC (RSC > SGC > PHC). Table S1). These significant pairwise differences were present across group subdivisions and hemispheres, consistently showing the same diffusivity pattern - shown in Supplementary Figure 1.

**Figure 2.**
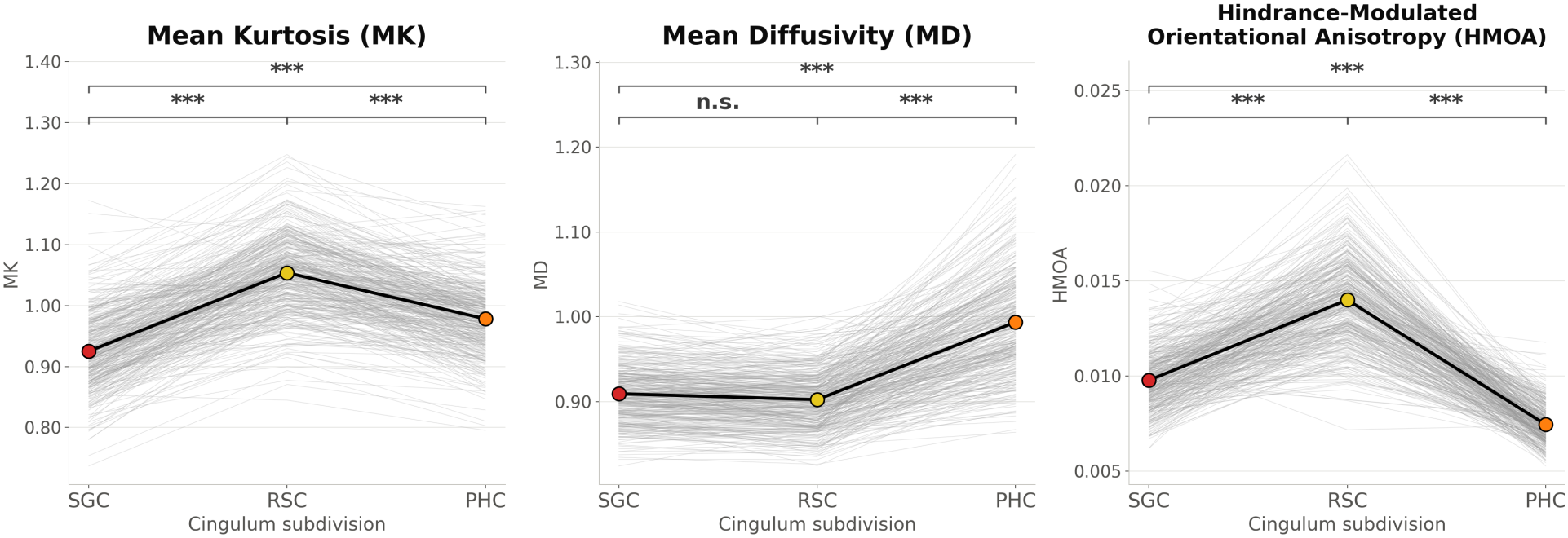
Microstructural profiles along the cingulum. Mean kurtosis (MK), mean diffusivity (MD) and hindrance-modulated orientational anisotropy (HMOA) in the subgenual (SGC) retrosplenial (RSC), parahippocampal (PHC) subdivisions of the cingulum, averaged across hemispheres. Each thin grey line is one participant (n = 342, participants with usable data for all three subdivisions). The black line shows the sample mean, with markers coloured by subdivision. Brackets show pairwise comparisons between subdivisions from a linear mixed model adjusted age, sex and education, with a random intercept for each participant. Comparisons are Tukey-corrected across the three contrasts,

### Aim 2. Group x Subdivision differences

Given these significant diffusivity properties differences between subdivisions, group effects were examined separately within each subdivision (Table 3). After Benjamini-Hochberg correction across nine models (3 subdivisions and 3 metrics), for the SGC, a group effect was found for MD only (F = 3.24, p = .050), and no diffusion metric showed a group effect in the RSC (all p ≥ .073). However in the PHC, group effects were present for all three metrics (MK: F = 4.67, p = .015; MD: F = 9.88, p < .001; HMOA: F = 4.15, p = .020), with the strongest F statistic for MD. The group × hemisphere interaction was not significant for any model after correction (all p ≥ .233), indicating that group differences were similar in both hemispheres.

**Table 3.** Subdivision-specific group × hemisphere mixed-effects models. Group differences in cingulum diffusion properties within each subdivision. Separate linear mixed-effects models for each metric and subdivision included group, hemisphere and their interaction as fixed factors, age, sex and years of education as covariates, and a random intercept per participant.

| **Subdivision** | ***N*** | **Group** |  | **Hemisphere** |  | **Group × Hemisphere** |  |
|  |  | **F** | ***p (FDR)*** | **F** | ***p*** | **F** | ***p (FDR)*** |
|---|---|---|---|---|---|---|---|
| **Mean kurtosis (MK)** |  |  |  |  |  |  |  |
| SGC | 344 | 0.78 | 0.571 | **52.64** | **< 0.001** | 0.29 | 0.835 |
| RSC | 348 | 2.75 | 0.073 | **14.69** | **< 0.001** | 0.77 | 0.835 |
| PHC | 346 | **4.67** | **0.015** | **8.92** | **0.003** | 3.13 | 0.233 |
| **Mean diffusivity (MD)** |  |  |  |  |  |  |  |
| SGC | 344 | **3.24** | **0.050** | 2.79 | 0.096 | 0.54 | 0.835 |
| RSC | 348 | 2.65 | 0.073 | 1.48 | 0.225 | 0.47 | 0.835 |
| PHC | 346 | **9.88** | **< 0.001** | 2.64 | 0.105 | 0.41 | 0.835 |
| **Hindrance-modulated orientational anisotropy (HMOA)** |  |  |  |  |  |  |  |
| SGC | 344 | 2.44 | 0.083 | **154.49** | **< 0.001** | 1.41 | 0.721 |
| RSC | 348 | 0.56 | 0.639 | **22.51** | **< 0.001** | 0.31 | 0.835 |
| PHC | 346 | **4.15** | **0.020** | 0.29 | 0.592 | 1.87 | 0.604 |

Figure 3 shows the estimated marginal means for each group, subdivision and metric. Pairwise group comparisons were performed with hemisphere retained as a fixed effect, so each contrast reflects the group effect estimated across both hemispheres (significant results shown on Figure 3, with all results in Table S2).

**Figure 3.**
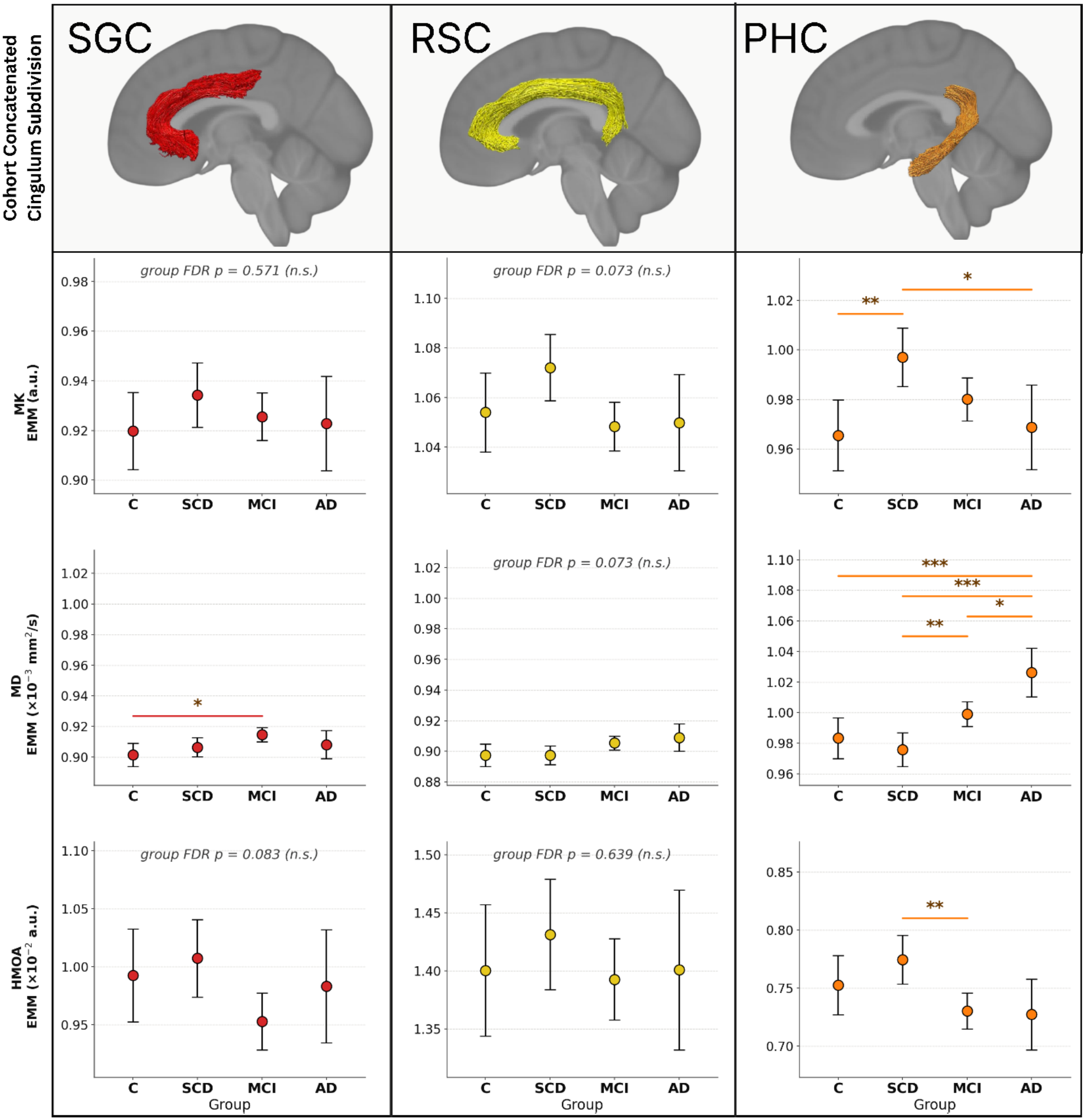
Differences in cingulum diffusion properties between Controls (C), Subjective Cognitive Decline (SCD), Mild Cognitive Impairment (MCI), and Probable Alzheimer’s Disease (AD). Points show estimated marginal means (EMMs) for mean kurtosis (MK, top row), mean diffusivity (MD, middle row) and hindrance-modulated orientational anisotropy (HMOA, bottom row, ×10⁻^2^) in the subgenual (SGC), retrosplenial (RSC) and parahippocampal (PHC) cingulum. EMMs with group, hemisphere and their interaction as fixed effects, age, sex and education as covariates, and a random intercept per participant. EMMs are averaged across hemispheres. Error bars show the 95% confidence interval of each EMM. Lines show Tukey-adjusted pairwise group differences, only tested where the main effect of group (Type III F test) had a Benjamini–Hochberg FDR-corrected p ≤ .05 across the nine models. Y-axis limits differ between subdivisions to allow for regional differences in baseline microstructure, but within each metric every axis covers the same numerical range, so vertical distances between groups can be compared directly across subdivisions.

For MK (top row Figure 3), there were no significant between group differences in the SGC and RSC, however for the PHC, MK followed a non-monotonic pattern across the continuum. MK was higher in SCD than in controls (d = 0.56, p = .004) and also higher in SCD compared to participants with AD (d = 0.51, p = .040).

Although the group × hemisphere interaction for PHC MK did not survive correction (p = .233; uncorrected p = .016), the hemispheres were examined separately as an exploratory analysis (Figure S2/Table S3), given previous reports of left-lateralised kurtosis changes in SCD in the hippocampus (Zhang et al., 2023). The non-monotonic pattern of increased MK in SCD was more evident in the *left* PHC, where MK was higher in SCD than in controls (d = 0.65, p < .001), MCI (d = 0.36, p = .014) and AD (d = 0.49, p = .030). In the right PHC, between group contrasts were in the same direction but did not reach significance after correction (all p (FDR) ≥ .160).

Between group differences in MD were significant for multiple contrasts in the PHC, where MD was greater in MCI and AD groups (Figure 3 middle right panel); AD showed significantly higher MD than controls (d = 0.75, p < 0.001), SCD (d = 0.86, p < 0.001), and MCI (d = 0.50, p = 0.014) respectively. Relative to SCD, MD was higher in the MCI group (d = 0.42, p = 0.005). For the other subdivisions, in the SGC, MD was significantly elevated in MCI relative to controls (d = 0.41, p = 0.021); no other SGC or RSC contrast survived correction.

Finally, HMOA pairwise group differences were also only found in the PHC, and the only significant contrast was HMOA, which was reduced in MCI relative to SCD (d = 0.43, p = 0.005), with the reduction in AD relative to SCD in the same direction but not surviving correction (d = 0.40, p = 0.060).

### Aim 3. Subdivision microstructure and its associations to cognition

Figure 4 shows partial Spearman correlations between the MK, MD and HMOA of each subdivision and the four cognitive outcomes across the whole sample, adjusted for age, sex and years of education. No directional prediction was made for MK, as it decreases with tissue loss but can increase with processes that contribute to microstructural complexity. Complete correlation scores across subdivisions are reported in Table S3. Because higher MD and lower HMOA indicate poorer white matter microstructure, an association of poorer microstructure with worsening cognition would be negative correlation coefficients for MD and positive coefficients for HMOA.

**Figure 4.**
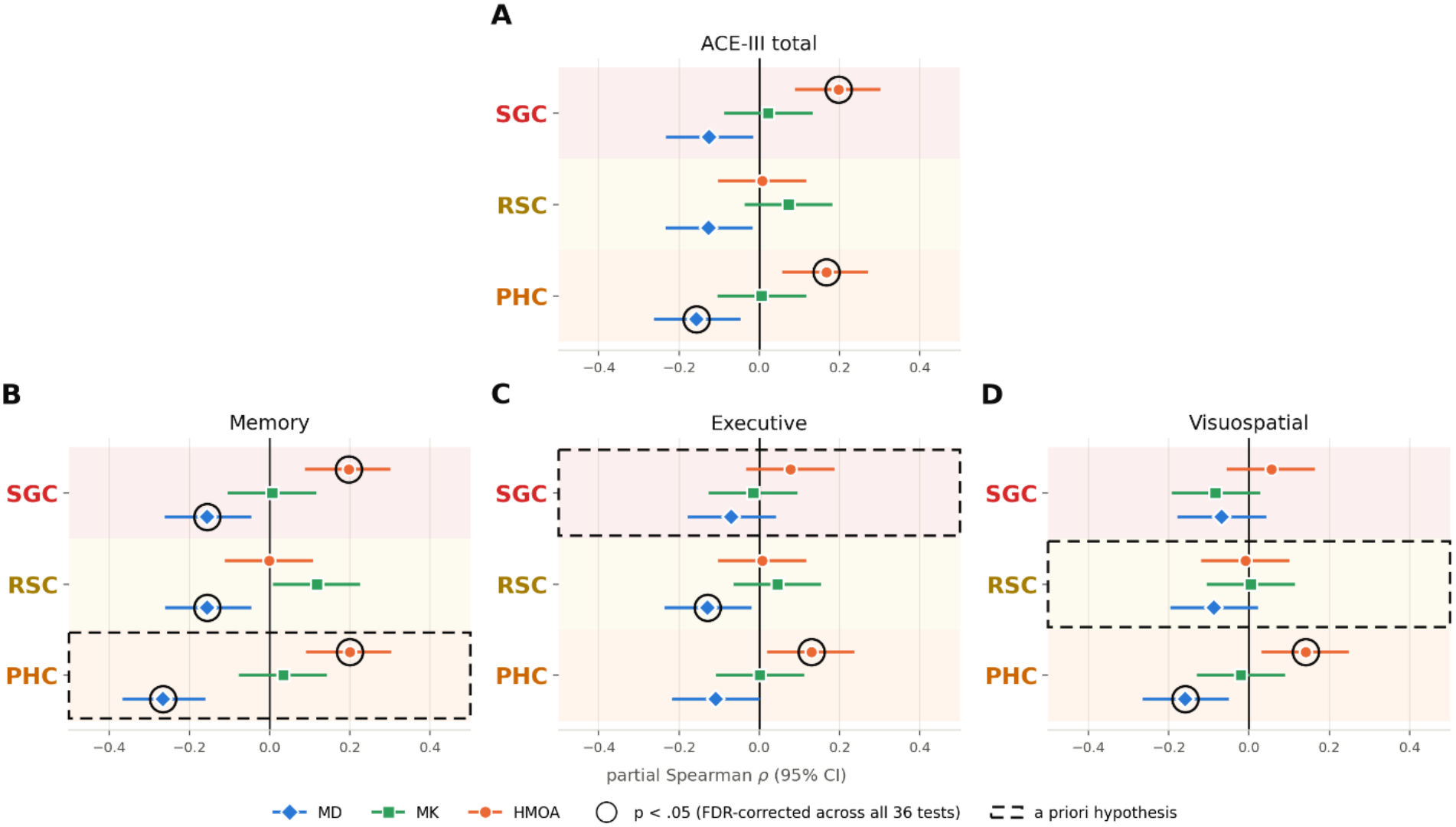
Partial Spearman correlation coefficients between cingulum subdivision diffusion metrics and cognitive scores across whole sample, adjusting for age, sex and education. Panels show ACE-III total score (top) and the memory, executive and visuospatial domains (bottom). Within each panel, estimates are plotted for the subgenual (SGC), retrosplenial (RSC) and parahippocampal (PHC) cingulum subdivisions, separately for hindrance-modulated orientational anisotropy (HMOA; orange circles). mean kurtosis (MK; green squares) and mean diffusivity (MD; blue diamonds). Markers show the partial correlation coefficient (r) and horizontal lines the 95% confidence interval. Dotted boxes indicate the a priori hypothesised associations, namely PHC with Memory; SGC with Executive Function; RSC with Visuospatial Processing. Open black rings indicate associations surviving Benjamini–Hochberg correction across all 36 tests (p< .05).

Consistent with our hypothesis, PHC diffusion properties were the most strongly associated with episodic memory in the direction expected for both diffusion metrics (Figure 4B; MD: r = −0.27; HMOA: r = 0.20). PHC microstructure was also associated, albeit more weakly, with global cognition (Figure 4A; MD: r = −0.16; HMOA: r = 0.17), visuospatial ability (Figure 4D; MD: r = −0.16; HMOA: r = 0.14) and, for HMOA only, executive function (Figure 4C; r = 0.13; MD: r = −0.11). MK showed no association with any cognitive scores.

Contrary to our hypothesis, SGC diffusion properties were not significantly associated with executive function (MD: r = −0.07; HMOA: r = 0.08; both p ≥ .22). SGC associations were instead found for global cognition and memory. RSC diffusivity was not significantly associated with visuospatial ability (MD: r = −0.09, p = .156; HMOA: r = −0.01, p = .94). RSC MD showed weak associations with memory and executive function (r = −0.13 to −0.16), whereas RSC HMOA was unrelated to any outcome (all |r| ≤ 0.01). Again, MK showed no significant association with any cognitive score in either RSC or SGC.

## Discussion

Most research to date on the role of the cingulum in Alzheimer’s disease (AD), has treated this major white matter bundle as a whole. The present study uniquely examines if diffusion properties varied across the subgenual cingulum (SGC), retrosplenial cingulum (RSC), and parahippocampal cingulum (PHC) subdivisions in a large cohort spanning the clinical-risk continuum for AD dementia. Furthermore, we investigated if dissecting the cingulum sub-divisions revealed distinct associations with cognitive function in domains typically affected in AD.

To this end, we used multi-shell deterministic tractography and the novel MegaTrack framework (Dell’Acqua et al., 2025) with sub-division dissections informed by the framework of Jones et al (2013). We extracted mean kurtosis (MK), mean diffusivity (MD), and hindrance-modulated orientational anisotropy (HMOA) in 348 participants including those with clinically-determine subjective cognitive decline (SCD), mild cognitive impairment (MCI), probable AD-dementia (AD), and similarly aged cognitively unimpaired participants.

Our pipeline for the cingulum sub-division reconstruction is straightforward to reproduce: the FreeSurfer ROIs used to define each subdivision are described in the methods. Because virtual dissection is performed once on the concatenated tractogram, spurious and anatomically implausible streamlines - which are a well-documented output of tractography algorithms (Maier-Hein et al., 2017) - are removed under a single set of criteria applied identically to every participant, rather than through repeated per-subject editing. This substantially reduces dissection time, applies a strict set of anatomical criteria rather than operator-dependent per-subject decisions, and limits the contribution of spurious streamlines to the microstructural estimates. Using this pipeline we were able to reconstruct over 98% of the tracts of interest.

### Subdivision-specific diffusion properties reflect cingulum microstructure heterogeneity

When considering the cohort as a whole, every diffusion metric differed between the three subdivisions, except MD which was the same in the SGC and RSC. The RSC showed the highest HMOA and MK, consistent with greater fibre coherence and restricted diffusion density in this compact medial segment, where fewer crossing populations and extra-cellular water diffusivities are expected (Dell’Acqua et al., 2013; Jensen & Helpern, 2010). The PHC showed the lowest HMOA and highest MD, likely reflecting its distinct anatomy, where fibres continually join and leave the bundle as it curves into the medial temporal lobe (Bubb et al., 2018; Jones et al., 2013), increasing orientational dispersion and thus decreasing coherence. Partial volume with adjacent hippocampal grey matter and CSF in the temporal horn, both less anisotropic than white matter, may also contribute to this (Pierpaoli & Basser, 1996).

These patterns of how diffusion metrics vary across subdivision closely match the results first described by Jones et al. (2013) using constrained spherical deconvolution and recently confirmed with a probabilistic tractography approach by Ricchi et al. (2025). Our results using Richardson Lucy Spherical Deconvolution and deterministic tractography also align with the axonal-tracing and functional-anatomical evidence that fibres continually join and leave the cingulum along its length, providing each segment with a unique microstructural integrity from differences in axonal calibre, tract crossing, packing density and myelination (Beckmann et al., 2009; Bubb et al., 2018; Heilbronner & Haber, 2014). Moreover, in our results, the different diffusion properties per subdivision that we found across the whole cohort, was a finding reproduced in every diagnostic group (Table S1). This result therefore provides evidence that there are microstructural differences within the sections of the cingulum related to anatomy and function, that are not disease-driven, and that treating the cingulum as a single homogeneous tract risks masking localised effects.

### The parahippocampal cingulum is the principal subdivision affected in groups at increasing risk of AD-dementia

We found that between group differences in diffusion properties were mostly found in the PHC, where there were multiple pair-wise differences between groups, and at least one difference in all three diffusion metrics. There were no differences in diffusion metrics between groups in the RSC, and in the SGC only effect for MD was different (greater in MCI participants compared to controls). The PHC tractography streamlines terminate in hippocampal grey matter, where neurofibrillary pathology appears earliest and neuronal loss is most severe in later stages of AD (Braak & Braak, 1991; Halliday, 2017). Alterations to white matter connecting these regions are therefore consistent with the earlier changes in the PHC, than in more anterior portions of the bundle like the SGC.

We found that MD of the PHC increased in MCI and AD compared to cognitively unimpaired groups. A graded pattern of increasing MD was also visible in the SGC and RSC, but only the MCI–control contrast in the SGC reached significance after correction. Elevated PHC MD relative to controls has been reported previously in individuals with MCI and AD (Ito et al., 2015; Ricchi et al., 2025). Increased MD in MCI and AD likely reflects expansion of the extracellular space related to atrophy, where axonal degeneration, demyelination and axonal thinning increase the fraction of unhindered water, contributing to increased MD (Stebbins & Murphy, 2009; Weston et al., 2020).

HMOA of the PHC was lower in MCI than in SCD, with a similar but non-significant difference between AD and SCD (pFDR = .06) suggesting a loss of fibre-specific anisotropy at the transition from subjective to objective cognitive impairment. Because HMOA is sensitive to both fibre coherence and diffusivity along the fibre (Dell’Acqua et al., 2013), this reduction may reflect early axonal loss or demyelination. This is consistent with fibre-specific reductions in the posterior cingulum in MCI compared to controls (Mito et al., 2018). For both MD and HMOA, contrasts referenced to SCD were consistently larger than those referenced to controls.

MK was the one metric to significantly distinguish SCD from controls. Unlike MD and HMOA, MK is estimated from multi-shell data and quantifies the deviation of the diffusion signal from Gaussian behaviour and indexing microstructural complexity rather than the magnitude or orientation of diffusion alone. Within the left PHC, MK was significantly elevated in SCD relative to controls and declined again in both MCI and AD relative to SCD showing an inverted-U across the continuum. The same contrasts were directionally consistent in the right PHC but did not survive correction.

Collectively our cross-sectional results in the PHC are suggestive of a biphasic pattern of diffusion properties in the AD risk continum - where diffusivity initially falls, anisotropy and restriction rises in early pathology, before reversing as microstructural barriers break down and neurodegeneration takes hold at later stages (Collij et al., 2021; Dong et al., 2020; Montal et al., 2018, 2021)

Although SCD did not differ significantly from controls on MD or HMOA, the direction of these differences (lower MD and higher HMOA in SCD) is consistent with this biphasic pattern. Comparable early increases in anisotropy have been reported with single-shell methods, including higher fixel-based measures in the isthmus cingulate in SCD (Lee et al., 2026), as well as higher FA and lower MD in the hippocampal cingulum of amyloid-positive cognitively unimpaired individuals (Racine et al., 2014). A similar non-monotonic trajectory has recently been described for cortical thickness: individuals who later converted to amyloid positivity showed thicker cortex and reduced thinning seven or more years before conversion (Roe et al., 2026).

The elevation of MK in SCD may likewise reflect an early increase in microstructural complexity that precedes the loss of diffusion barriers in MCI and AD (Praet et al., 2018) A left-lateralised hippocampal MK increase in SCD, followed by a decline in AD, has been reported in a small sample (H. Zhang et al., 2023), and elevated MK has been reported in the amygdala (Flaherty et al., 2024). Several studies report decreased MK in Alzheimer’s Disease pathology relative to controls, in both white and grey matter (Falangola et al., 2023; Gong et al., 2013; Struyfs et al., 2015).

If SCD is marked by a transient shift in microstructure, this would also explain why contrasts referenced to SCD were consistently larger than those referenced to controls: SCD sits at the opposite end of the curve from MCI and AD dementia, so later changes are measured from a more extreme starting point. Multi-shell metrics such as MK may therefore be sensitive to early-stage changes that tensor metrics do not capture.

One candidate mechanism for this non-monotonic diffusivity pattern seen in our results and recent literature is neuroinflammation, induced by or preceding amyloid pathology. Diffusion MRI is sensitive to glial morphology- in rodent models, multi-compartment diffusion signals have been shown to capture microglial and astrocytic activation independently of neuronal loss, with corresponding associations to histological microglial markers in human tissue (Garcia-Hernandez et al., 2022). Plasma GFAP, a marker of reactive astrocytes, is elevated in amyloid-positive cognitively unimpaired individuals (Pereira et al., 2021), and TSPO-PET shows microglial activation at the prodromal and possibly preclinical stages, where it appears to be protective of Amyloid burden (Hamelin et al., 2016). Because we did not have direct measures of inflammation or amyloid burden, this interpretation remains speculative. Pairing multi-shell diffusion with fluid biomarkers of glial activation or amyloid (e.g., plasma, PET) would allow this to be tested directly.

### Associations of subdivision diffusion metrics and cognition

We hypothesised that SGC microstructure would be associated with executive function and PHC microstructure with episodic memory, given the cortical and subcortical targets of these subdivisions. In line with our hypotheses, we found that out of all subdivisions, diffusion metrics measured in the PHC were the most strongly associated with episodic memory in the expected direction (increased MD and decreased HMOA with worsening cognition). PHC diffusion metrics were also associated with global cognition, executive function (just for HMOA) and visual spatial processing, but the largest correlation co-efficient was for the PHC and memory. This finding is consistent with the PHC’s role as the principal route between the hippocampal formation and the posterior cingulate and retrosplenial cortex (Bubb et al., 2018; Vann et al., 2009), and with previous tractography work linking PHC microstructure to episodic memory in MCI (Metzler-Baddeley, Jones, et al., 2012). Associations with non-memory domains are in keeping with reports linking parahippocampal white matter to visuospatial performance (Skandalakis et al., 2021) and with the broad cognitive consequences of medial temporal degeneration in a clinical sample.

The hypothesised association between the SGC and executive function was not supported by our results. One explanation lies in what the cognitive composites capture. Our executive composite (category switching, letter fluency, colour–word interference and Trail Making) draws mainly on dorsolateral prefrontal and fronto-parietal control networks, whereas the SGC as defined here links subgenual and orbitofrontal cortex with the posterior cingulate, regions more closely tied to affective regulation and valuation than to cognitive control (Bush et al., 2000; M. F. Rushworth et al., 2012) Previous work linking cingulum microstructure to cognitive control has implicated the dorsal anterior cingulum (Metzler-Baddeley et al., 2012), fibres that our SGC definition does not fully capture. Instead, the SGC was associated with memory and global cognition.

We hypothesised a possible weak association between RSC diffusion metrics and visuospatial ability given the paucity of literature in this field. Our data we found no significant association. This null result should be read in light of the measure: the visuospatial composite (Judgement of Line Orientation and Block Design) indexes visuoperceptual and visuoconstructional ability, not uniquely the spatial navigation and integration of spatial and mnemonic information attributed to the retrosplenial cortex (Vann et al., 2009). A direct test of RSC function would require more specialised navigation or spatial memory tasks not available in our neuropsychological battery. The weaker associations of RSC MD with memory and executive function, but coupled with the finding of no association for RSC HMOA in any domain, indicate a more widespread alteration in diffusivity, rather than domain-specificity.

MK was not associated with any cognitive domain. This is consistent with our non-monotonic pattern observed across the risk continuum: if MK rises in SCD before declining in MCI and AD, a monotonic (rank-based) correlation across the whole sample would be expected to miss it.

### Conclusion

This work characterised the diffusion properties of three cingulum subdivisions across a cohort spanning the AD risk continuum. Diffusion metrics differed for the subgenual, retrosplenial and parahippocampal cingulum, providing evidence of varied microstructural properties along the length of the tract. The strongest evidence for AD-risk related changes (between clinical group) and associations with poorer cognitive performance, were found almost entirely in the parahippocampal subdivision, supporting the notion that this subdivision should be further investigated. We found in the PHC a biphasic between-group pattern consistent across diffusion metrics, most notably in mean kurtosis with an increased value in the SCD group compared to both controls and those with AD-dementia. Possible reasons for this finding in a cognitively unimpaired group, are an early neuroinflammatory response that requires further validation.

## Acknowledgements

We sincerely thank all DPRC participants who generously gave their time to this study, and the Dementia Prevention Research Clinic staff for their for their assistance with participant recruitment and assessments. The authors thank staff at the Centre for Advanced MRI at the University of Auckland and Pacific Radiology Group (Christchurch and Dunedin) for performing the MRI scanning, and the Centre for eResearch, University of Auckland, for computing resources and support.

## Supplementary Material

**Table S1.** Pairwise contrasts between cingulum subdivisions for each diffusion metric, pooled across groups and within each diagnostic group.

| Group | Contrast | Estimate | SE | *t* | p (Tukey) |
|---|---|---|---|---|---|
| Mean kurtosis (MK) |  |  |  |  |  |
| All (left) | SGC – RSC | -0.140 | 0.0044 | -32.09 | < 0.001 |
|  | SGC – PHC | -0.076 | 0.0044 | -17.47 | < 0.001 |
|  | RSC – PHC | 0.064 | 0.0043 | 14.61 | < 0.001 |
| All (right) | SGC – RSC | -0.117 | 0.0044 | −26.59 | < 0.001 |
|  | SGC – PHC | -0.030 | 0.0044 | −6.82 | < 0.001 |
|  | RSC – PHC | 0.088 | 0.0043 | 20.47 | < 0.001 |
| All (left / right) | SGC – RSC | -0.130 | 0.0038 | -33.76 | < 0.001 |
|  | SGC – PHC | -0.051 | 0.0039 | -13.18 | < 0.001 |
|  | RSC – PHC | 0.079 | 0.0038 | 20.60 | < 0.001 |
| Control | SGC – RSC | -0.131 | 0.0080 | -16.32 | < 0.001 |
|  | SGC – PHC | -0.040 | 0.0081 | -4.88 | < 0.001 |
|  | RSC – PHC | 0.091 | 0.0081 | 11.32 | < 0.001 |
| SCD | SGC – RSC | -0.135 | 0.0068 | -19.79 | < 0.001 |
|  | SGC – PHC | -0.058 | 0.0068 | -8.46 | < 0.001 |
|  | RSC – PHC | 0.077 | 0.0068 | 11.37 | < 0.001 |
| MCI | SGC – RSC | -0.124 | 0.0051 | -24.34 | < 0.001 |
|  | SGC – PHC | -0.056 | 0.0051 | -11.06 | < 0.001 |
|  | RSC – PHC | 0.067 | 0.0051 | 13.30 | < 0.001 |
| AD | SGC – RSC | -0.130 | 0.0100 | -12.98 | < 0.001 |
|  | SGC – PHC | -0.050 | 0.0100 | -4.99 | < 0.001 |
|  | RSC – PHC | 0.080 | 0.0099 | 8.06 | < 0.001 |
| Mean diffusivity (MD) |  |  |  |  |  |
| All (left) | SGC – RSC | 0.009 | 0.0031 | 2.90 | 0.011 |
|  | SGC – PHC | −0.086 | 0.0031 | -27.85 | < 0.001 |
|  | RSC – PHC | -0.095 | 0.0031 | -30.84 | < 0.001 |
| All (right) | SGC – RSC | 0.004 | 0.0031 | 1.39 | 0.346 |
|  | SGC – PHC | -0.083 | 0.0031 | -26.79 | < 0.001 |
|  | RSC – PHC | -0.087 | 0.0031 | -28.28 | < 0.001 |
| All (pooled) | SGC – RSC | 0.005 | 0.0026 | 1.82 | 0.164 |
|  | SGC – PHC | -0.089 | 0.0026 | -33.99 | < 0.001 |
|  | RSC – PHC | -0.093 | 0.0026 | -36.00 | < 0.001 |
| Control | SGC – RSC | 0.003 | 0.0054 | 0.52 | 0.845 |
|  | SGC – PHC | -0.080 | 0.0055 | -14.54 | < 0.001 |
|  | RSC – PHC | -0.083 | 0.0055 | -15.13 | < 0.001 |
| SCD | SGC – RSC | 0.008 | 0.0046 | 1.68 | 0.212 |
|  | SGC – PHC | -0.069 | 0.0046 | -15.01 | < 0.001 |
|  | RSC – PHC | -0.077 | 0.0046 | -16.75 | < 0.001 |
| MCI | SGC – RSC | 0.009 | 0.0034 | 2.74 | 0.017 |
|  | SGC – PHC | -0.085 | 0.0034 | -24.71 | < 0.001 |
|  | RSC – PHC | -0.094 | 0.0034 | -27.51 | < 0.001 |
| AD | SGC – RSC | -0.001 | 0.0068 | -0.16 | > 0.900 |
|  | SGC – PHC | -0.121 | 0.0068 | -17.87 | < 0.001 |
|  | RSC – PHC | -0.120 | 0.0067 | -17.85 | < 0.001 |
| Hindrance-modulated orientational anisotropy (HMOA) |  |  |  |  |  |
| All (left) | SGC – RSC | -0.00376 | 0.00015 | -23.61 | < 0.011 |
|  | SGC – PHC | 0.00337 | 0.00016 | 21.09 | < 0.001 |
|  | RSC – PHC | 0.00713 | 0.00015 | 44.81 | < 0.001 |
| All (right) | SGC – RSC | -0.0047 | 0.00015 | -29.52 | 0.346 |
|  | SGC – PHC | 0.00126 | 0.00016 | 7.92 | < 0.001 |
|  | RSC – PHC | 0.00597 | 0.00015 | 37.52 | < 0.001 |
| All (pooled) | SGC – RSC | -0.0042 | 0.00014 | -30.84 | < 0.001 |
|  | SGC – PHC | 0.0024 | 0.00014 | 17.44 | < 0.001 |
|  | RSC – PHC | 0.0065 | 0.00014 | 48.44 | < 0.001 |
| Control | SGC – RSC | -0.0038 | 0.00028 | -13.52 | < 0.001 |
|  | SGC – PHC | 0.0024 | 0.00029 | 8.37 | < 0.001 |
|  | RSC – PHC | 0.0062 | 0.00028 | 21.87 | < 0.001 |
| SCD | SGC – RSC | -0.0041 | 0.00024 | -16.94 | < 0.001 |
|  | SGC – PHC | 0.0023 | 0.00024 | 9.63 | < 0.001 |
|  | RSC – PHC | 0.0064 | 0.00024 | 26.65 | < 0.001 |
| MCI | SGC – RSC | -0.0045 | 0.00018 | -24.89 | < 0.001 |
|  | SGC – PHC | 0.0022 | 0.00018 | 12.46 | < 0.001 |
|  | RSC – PHC | 0.0067 | 0.00018 | 37.42 | < 0.001 |
| AD | SGC – RSC | -0.0044 | 0.00035 | -12.39 | < 0.001 |
|  | SGC – PHC | 0.0025 | 0.00035 | 7.22 | < 0.001 |
|  | RSC – PHC | 0.0069 | 0.00035 | 19.75 | < 0.001 |

**Figure S1.**
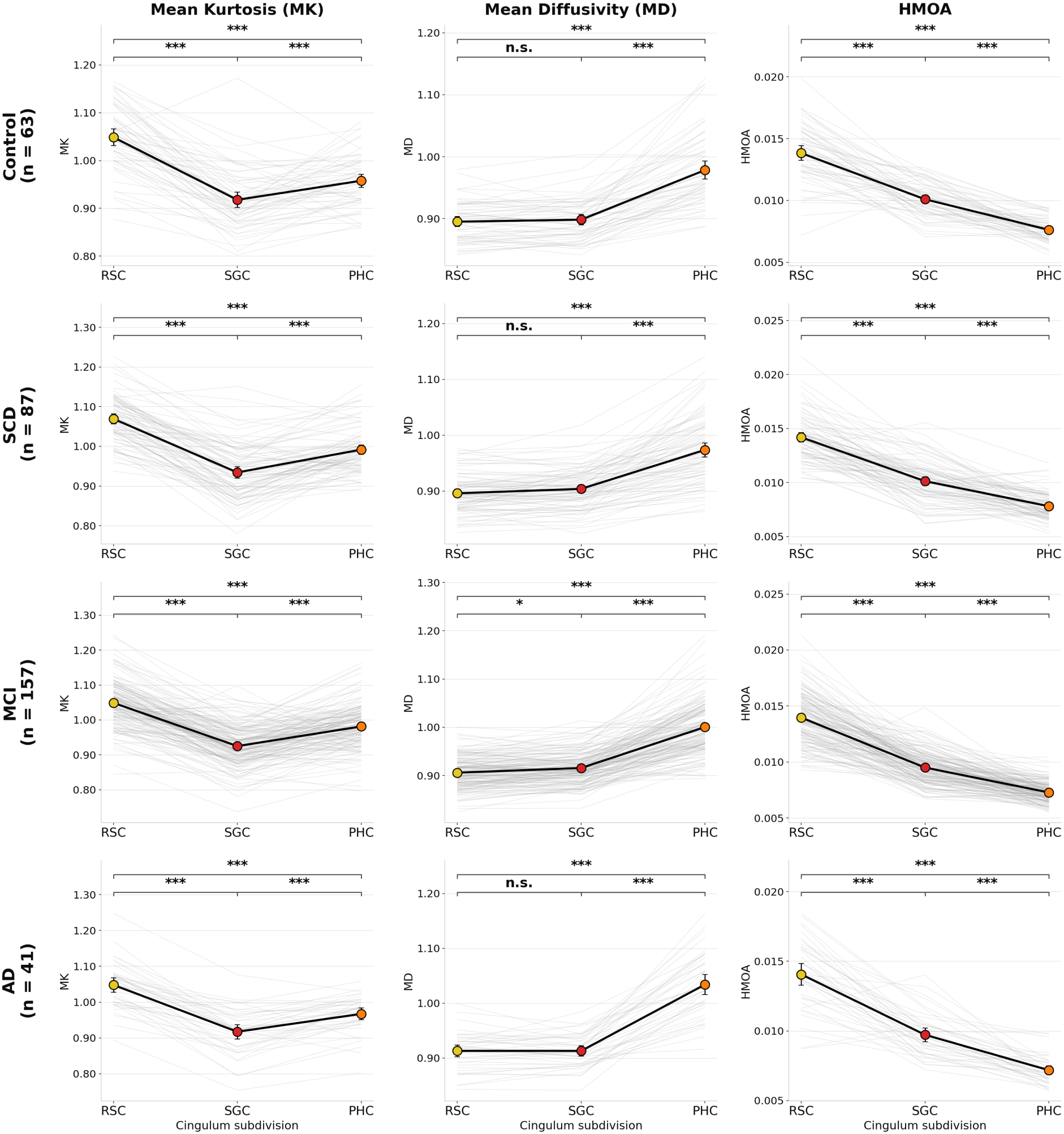

**Figure S2.**
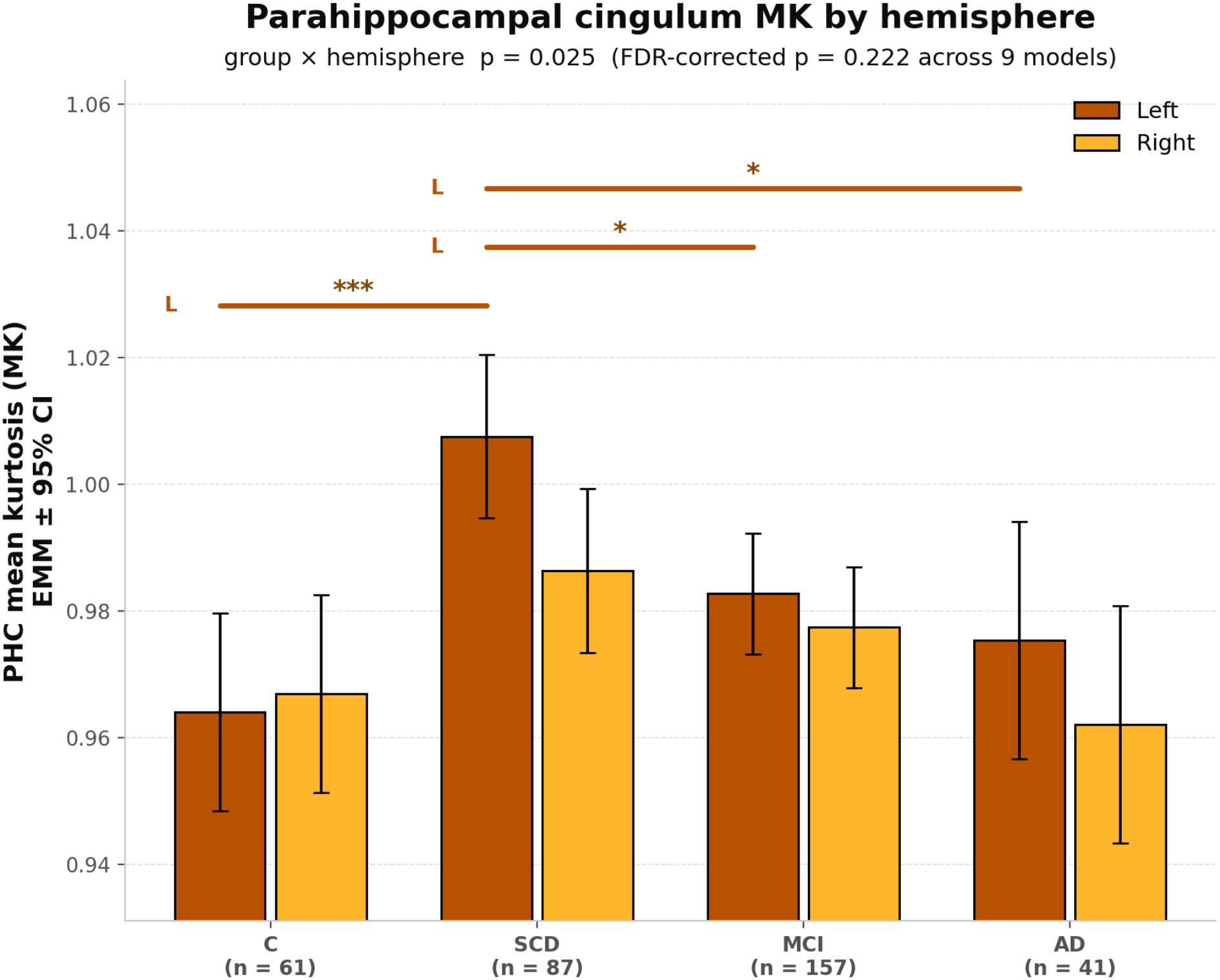

**Table S2.** Pairwise group contrasts in cingulum diffusion metrics.

| **Subdivision** | ***n*** | **Group p (uncorrected)** | **Hemisphere** | **Contrast** | **Estimate** | ***p (Tukey)*** | ***Cohen's d*** |
|---|---|---|---|---|---|---|---|
| **Mean kurtosis (MK)** |  |  |  |  |  |  |  |
| SGC | 344 | 0.506 | Pooled | Control − SCD | -0.0145 | 0.487 | -0.22 |
|  |  |  |  | Control − MCI | -0.0057 | > 0.900 | -0.09 |
|  |  |  |  | Control − AD | -0.0030 | > 0.900 | -0.05 |
|  |  |  |  | SCD − MCI | 0.0087 | 0.693 | 0.14 |
|  |  |  |  | SCD − AD | 0.0115 | 0.739 | 0.17 |
|  |  |  |  | MCI − AD | 0.0027 | > 0.900 | 0.05 |
| RSC | 348 | 0.041 | Pooled | Control − SCD | -0.0180 | 0.311 | -0.28 |
|  |  |  |  | Control − MCI | 0.0057 | > 0.900 | 0.09 |
|  |  |  |  | Control − AD | 0.0041 | > 0.900 | 0.06 |
|  |  |  |  | **SCD − MCI** | **0.0237** | **0.028** | **0.38** |
|  |  |  |  | SCD − AD | 0.0222 | 0.256 | 0.37 |
|  |  |  |  | MCI − AD | -0.0016 | > 0.900 | -0.02 |
| PHC | 346 | 0.003 | Pooled | **Control − SCD** | **-0.0315** | **0.004** | **-0.56** |
|  |  |  |  | Control − MCI | -0.0146 | 0.324 | -0.24 |
|  |  |  |  | Control − AD | -0.0033 | > 0.900 | -0.06 |
|  |  |  |  | SCD − MCI | 0.0169 | 0.110 | 0.28 |
|  |  |  |  | **SCD − AD** | **0.0282** | **0.040** | **0.51** |
|  |  |  |  | MCI − AD | 0.0113 | 0.633 | 0.19 |
|  |  |  | Left† | **Control − SCD** | **-0.0435** | **< 0.001** | **-0.65** |
|  |  |  |  | Control − MCI | -0.0187 | 0.192 | -0.28 |
|  |  |  |  | Control − AD | -0.0114 | 0.776 | -0.19 |
|  |  |  |  | **SCD − MCI** | **0.0248** | **0.014** | **0.36** |
|  |  |  |  | **SCD − AD** | **0.0322** | **0.030** | **0.49** |
|  |  |  |  | MCI − AD | 0.0073 | 0.900 | 0.11 |
|  |  |  | Right† | Control − SCD | -0.0194 | 0.228 | -0.33 |
|  |  |  |  | Control − MCI | -0.0104 | 0.661 | -0.16 |
|  |  |  |  | Control − AD | 0.0048 | > 0.900 | 0.08 |
|  |  |  |  | SCD − MCI | 0.0090 | 0.673 | 0.14 |
|  |  |  |  | SCD − AD | 0.0243 | 0.160 | 0.44 |
|  |  |  |  | MCI − AD | 0.0153 | 0.483 | 0.24 |
| **Mean diffusivity (MD)** |  |  |  |  |  |  |  |
| SGC | 344 | 0.021 | Pooled | Control − SCD | -0.0049 | 0.726 | -0.14 |
|  |  |  |  | **Control − MCI** | **-0.0131** | **0.021** | **-0.41** |
|  |  |  |  | Control − AD | -0.0066 | 0.677 | -0.21 |
|  |  |  |  | SCD − MCI | -0.0082 | 0.175 | -0.25 |
|  |  |  |  | SCD − AD | -0.0017 | > 0.900 | -0.05 |
|  |  |  |  | MCI − AD | 0.0065 | 0.591 | 0.20 |
| RSC | 348 | 0.047 | Pooled | Control − SCD | 0.0000 | > 0.900 | 0.00 |
|  |  |  |  | Control − MCI | -0.0080 | 0.264 | -0.25 |
|  |  |  |  | Control − AD | -0.0116 | 0.198 | -0.35 |
|  |  |  |  | SCD − MCI | -0.0080 | 0.166 | -0.24 |
|  |  |  |  | SCD − AD | -0.0116 | 0.149 | -0.33 |
|  |  |  |  | MCI − AD | -0.0036 | 0.884 | -0.11 |
| PHC | 346 | < 0.001 | Pooled | Control − SCD | 0.0075 | 0.800 | 0.13 |
|  |  |  |  | Control − MCI | -0.0157 | 0.202 | -0.29 |
|  |  |  |  | **Control − AD** | **-0.0430** | **< 0.001** | **-0.75** |
|  |  |  |  | **SCD − MCI** | **-0.0231** | **0.005** | **-0.42** |
|  |  |  |  | **SCD − AD** | **-0.0504** | **< 0.001** | **-0.86** |
|  |  |  |  | **MCI − AD** | **-0.0273** | **0.014** | **-0.50** |
| **Hindrance-modulated orientational anisotropy (HMOA)** |  |  |  |  |  |  |  |
| SGC | 344 | 0.062 | Pooled | Control − SCD | -0.00015 | > 0.900 | -0.09 |
|  |  |  |  | Control − MCI | 0.00040 | 0.357 | 0.27 |
|  |  |  |  | Control − AD | 0.00009 | > 0.900 | 0.06 |
|  |  |  |  | SCD − MCI | 0.00054 | 0.052 | 0.34 |
|  |  |  |  | SCD − AD | 0.00024 | 0.838 | 0.13 |
|  |  |  |  | MCI − AD | -0.00030 | 0.674 | -0.21 |
| RSC | 348 | 0.639 | Pooled | Control − SCD | -0.00031 | 0.818 | -0.14 |
|  |  |  |  | Control − MCI | 0.00008 | > 0.900 | 0.03 |
|  |  |  |  | Control − AD | -0.00001 | > 0.900 | 0.00 |
|  |  |  |  | SCD − MCI | 0.00039 | 0.568 | 0.18 |
|  |  |  |  | SCD − AD | 0.00030 | 0.886 | 0.14 |
|  |  |  |  | MCI − AD | -0.00008 | > 0.900 | -0.04 |
| PHC | 346 | 0.006 | Pooled | Control − SCD | -0.00022 | 0.539 | -0.20 |
|  |  |  |  | Control − MCI | 0.00022 | 0.466 | 0.24 |
|  |  |  |  | Control − AD | 0.00025 | 0.586 | 0.26 |
|  |  |  |  | **SCD − MCI** | **0.00044** | **0.005** | **0.43** |
|  |  |  |  | SCD − AD | 0.00047 | 0.060 | 0.40 |
|  |  |  |  | MCI − AD | 0.00003 | > 0.900 | 0.03 |

**Table S3.** Partial correlations between cingulum diffusion metrics and ACE-III cognitive scores in the whole sample-FDR corrected for 36 tests.

| **Subdivision** | **Domain** | **Whole sample<br>(n = 341–346)** |  |  |
|  |  | **r [95% CI]** | ***p*** | ***p (FDR)*** |
|---|---|---|---|---|
| **Hindrance-modulated orientational anisotropy (HMOA)** |  |  |  |  |
| **SGC** | **ACE-III total** | **0.20 [0.09, 0.30]** | **< 0.001** | **0.002** |
|  | **Memory** | **0.20 [0.09, 0.30]** | **< 0.001** | **0.002** |
|  | Executive | 0.08 [−0.03, 0.18] | 0.151 | 0.287 |
|  | Visuospatial | 0.06 [−0.05, 0.16] | 0.310 | 0.485 |
| **RSC** | ACE-III total | 0.01 [−0.10, 0.11] | 0.899 | 0.974 |
|  | Memory | 0.00 [−0.11, 0.10] | 0.975 | 0.975 |
|  | Executive | 0.01 [−0.10, 0.11] | 0.902 | 0.974 |
|  | Visuospatial | −0.01 [−0.12, 0.10] | 0.859 | 0.974 |
| **PHC** | **ACE-III total** | **0.17 [0.06, 0.27]** | **0.002** | **0.014** |
|  | **Memory** | **0.20 [0.10, 0.30]** | **< 0.001** | **0.002** |
|  | **Executive** | **0.13 [0.02, 0.23]** | **0.016** | **0.049** |
|  | **Visuospatial** | **0.14 [0.04, 0.24]** | **0.009** | **0.031** |
| **Mean kurtosis (MK)** |  |  |  |  |
| **SGC** | ACE-III total | 0.02 [−0.08, 0.13] | 0.672 | 0.930 |
|  | Memory | 0.01 [−0.10, 0.11] | 0.904 | 0.974 |
|  | Executive | −0.02 [−0.12, 0.09] | 0.778 | 0.974 |
|  | Visuospatial | −0.08 [−0.19, 0.02] | 0.126 | 0.251 |
| **RSC** | ACE-III total | 0.07 [−0.03, 0.18] | 0.173 | 0.311 |
|  | Memory | 0.12 [0.01, 0.22] | 0.028 | 0.067 |
|  | Executive | 0.05 [−0.06, 0.15] | 0.397 | 0.596 |
|  | Visuospatial | 0.01 [−0.10, 0.11] | 0.920 | 0.974 |
| **PHC** | ACE-III total | 0.01 [−0.10, 0.11] | 0.906 | 0.974 |
|  | Memory | 0.03 [−0.07, 0.14] | 0.531 | 0.764 |
|  | Executive | 0.00 [−0.10, 0.11] | 0.971 | 0.975 |
|  | Visuospatial | −0.02 [−0.13, 0.09] | 0.712 | 0.949 |
| **Mean Diffusivity (MD)** |  |  |  |  |
| SGC | ACE-III total | −0.12 [−0.23, −0.02] | 0.021 | 0.054 |
|  | **Memory** | **−0.16 [−0.26, −0.05]** | **0.004** | **0.016** |
|  | Executive | −0.07 [−0.17, 0.04] | 0.201 | 0.340 |
|  | Visuospatial | −0.07 [−0.17, 0.04] | 0.208 | 0.340 |
| RSC | ACE-III total | −0.13 [−0.23, −0.02] | 0.019 | 0.052 |
|  | **Memory** | **−0.16 [−0.26, −0.05]** | **0.004** | **0.016** |
|  | **Executive** | **−0.13 [−0.23, −0.02]** | **0.016** | **0.049** |
|  | Visuospatial | −0.09 [−0.19, 0.02] | 0.104 | 0.220 |
| PHC | **ACE-III total** | **−0.16 [−0.26, −0.05]** | **0.004** | **0.016** |
|  | **Memory** | **−0.27 [−0.36, −0.16]** | **< 0.001** | **< 0.001** |
|  | Executive | −0.11 [−0.21, 0.00] | 0.044 | 0.098 |
|  | **Visuospatial** | **−0.16 [−0.26, −0.05]** | **0.003** | **0.016** |

